# DOT1L Maintains the Adult Cardiomyocyte Maturation Phenotype and Its Loss Improves Remodeling After Myocardial Infarction

**DOI:** 10.64898/2026.12.26.776831

**Authors:** Cecilia Facchi, Zhe Yu, Nadia Fanotti, Giovanni Paracini, Michael G. B. Hayes, Mattia Chiesa, Emanuele Pizzo, Carola D’Onofrio, Filippo Bergeretti, Nancy D Dalton, Yusu Gu, Kirk L Peterson, Ju Chen, Sven Heinz, Nuno Guimarães-Camboa, Sylvia M. Evans, Paola Cattaneo

## Abstract

Adult cardiomyocyte maturation is essential for lifelong cardiac function but is accompanied by a profound loss of regenerative capacity. While the mechanisms governing cardiomyocyte maturation have been extensively investigated, the epigenetic mechanisms required to maintain the mature phenotype throughout adult life remain poorly understood. Here, using inducible cardiomyocyte-specific *Dot1l* deletion in adult mice, we identify the histone methyltransferase DOT1L as a critical regulator of mature cardiomyocyte identity. Short-term DOT1L depletion induced coordinated transcriptional and structural remodeling consistent with partial dedifferentiation, accompanied by increased cell-cycle activity, without compromising cardiac systolic function. In contrast, prolonged DOT1L deficiency resulted in progressive cardiac dysfunction and reduced survival. Notably, when myocardial infarction was induced within this initial temporal window of preserved cardiac function, DOT1L-deficient hearts exhibited improved early functional recovery and reduced scar formation. Together, these findings establish DOT1L as a critical epigenetic regulator of adult cardiomyocyte phenotype maintenance and suggest that transient modulation of cardiomyocyte maturation may generate a permissive cellular state that favors myocardial repair after injury.

## INTRODUCTION

Adult mammalian cardiomyocytes (CMs) acquire a highly specialized structural and transcriptional phenotype after birth that is essential for lifelong contractile performance but is accompanied by a profound reduction in regenerative capacity. Although pathways governing CM maturation have been extensively characterized, less is known about the mechanisms required to preserve this phenotype throughout life. Identifying these mechanisms is important, as modulation of CM state may influence the myocardial response to injury (*1, 2*).

DOT1L is the sole histone methyltransferase catalyzing histone H3 lysine 79 methylation and plays essential roles in embryonic cardiogenesis and postnatal CM cell-cycle withdrawal (*3-5*). However, whether DOT1L continues to regulate cardiomyocyte biology after maturation remains unknown. We therefore investigated consequences of inducible cardiomyocyte-specific Dot1l deletion in adult mice during physiological ageing and after myocardial infarction (MI).

## RESULTS

### DOT1L is required to maintain adult cardiomyocyte homeostasis

To investigate DOT1L function after cardiac development, we generated inducible cardiomyocyte-specific *Dot1l* knockout mice using the *Myh6-MerCreMer* allele (Fig 1A). Tamoxifen efficiently reduced *Dot1l* expression in adult CMs and markedly decreased H3K79 dimethylation, confirming loss of DOT1L enzymatic activity (Fig 1B-C).

**FIG 1.**
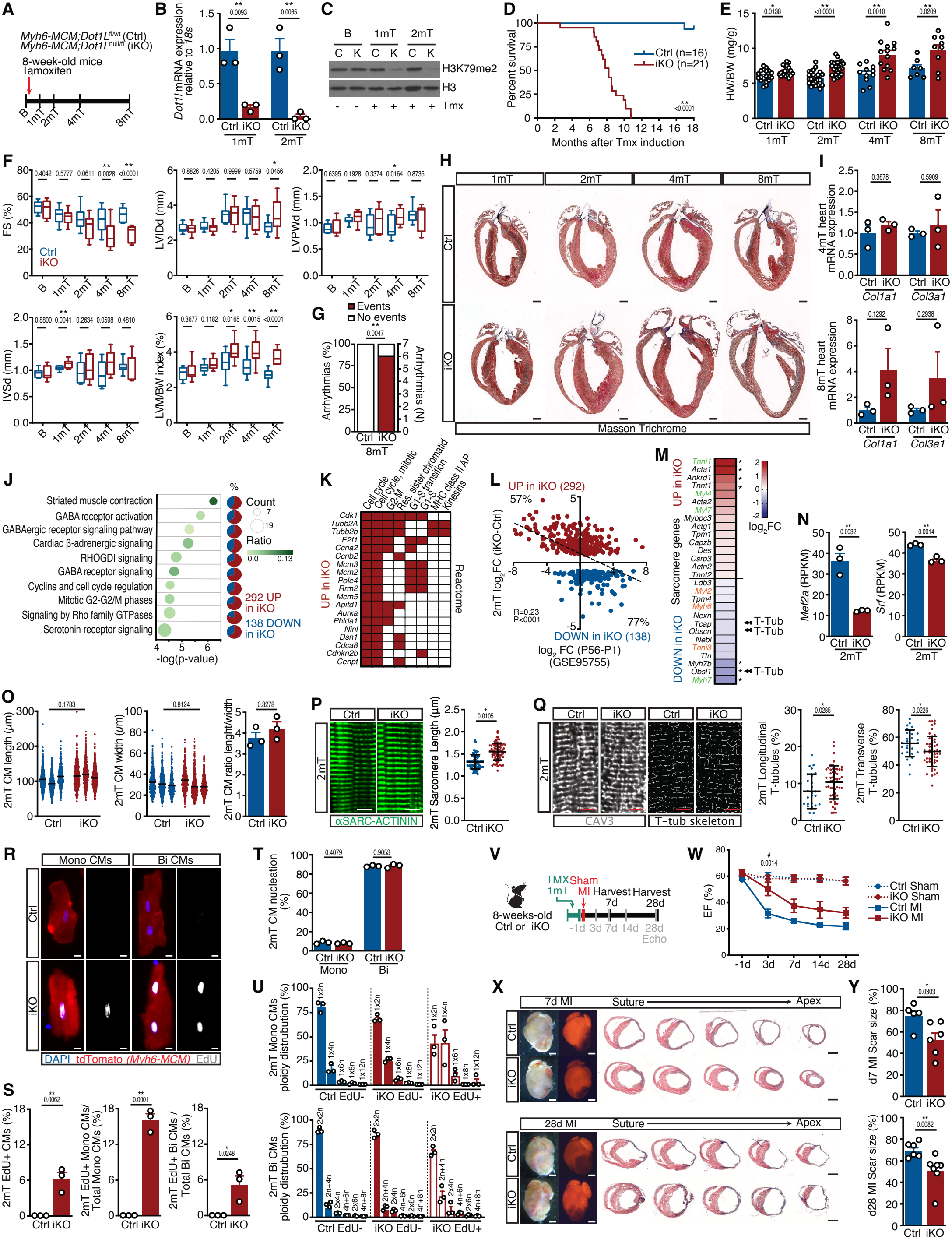
**A,** Schematic experimental timeline for cardiomyocyte-specific ablation of *Dot1l* in adult murine tissue. *Myh6-MerCreMer*^+/*WT*^; *Dot1l*^*WT/flox*^ mice (herein designated as DOT1L Ctrl or controls) and inducible knockout *Myh6-MerCreMer*^+/*WT*^; *Dot1l*^*Δ/flox*^ littermate mice (herein designated as iKO or mutants) were injected once a day with Tamoxifen (Tmx, 80mg/kg) for 5 days starting at 8 weeks of age. Hearts were harvested 1-month (1mT), 2 months (2mT), 4 months (4mT) and 8 months (8mT) post Tmx injections for downstream analyses. **B**, qPCR analysis using primers hybridizing in exon 2 (floxed exon) of *Dot1l* showing robust downregulation in iKO versus Ctrl, confirming efficient *Dot1l* gene ablation. mRNA was extracted from Langendorff-isolated adult CMs at 1mT and 2mT. **C**, Loss of enzymatic function of DOT1L in iKO was confirmed at protein level by western blot against dimethylation of lysine 79 on histone 3 (H3K79me2). Total H3 was used as internal loading control. **D**, Kaplan-Meier curve showing a lethal phenotype in iKOs. Lethality started at 6mT post-Tmx and no iKO survived past 11mT (n=16 for Ctrl and n=21 for iKO). **E**, Quantification of heart weight/body weight (HW/BW) ratio across the experimental timeline showed progressively increased heart size in iKOs compared to Ctrls (Ctrl 1mT n =19; iKO 1mT n=19; Ctrl 2mT n=26; iKO 2mT n=24; Ctrl 4mT n=11; iKO 4mT n=13; Ctrl 8mT n=7; iKO 8mT n=9). **F**, Echocardiographic assessment of left ventricular function identified reduced fractional shortening (FS%) at 4mT and 8mT but not at earlier timepoints (top left panel). iKO mice exhibit increased septal and posterior wall thickness (IVSd and LVPWd) and clear increase of the left ventricular mass/body weight (LVM/BW) index (left bottom panel) from 2mT. Cardiac dilatation (LVIDd) was evident only at the latest timepoint both in systole and dyastole (8mT) (Ctrl Baseline (B) n= 12; iKO Baseline n=11; Ctrl 1mT n=12; iKO 1mT n=10; Ctrl 2mT n=13; iKO 2mT n=13; Ctrl 4mT n=13; iKO 4mT n=13; Ctrl 8mT n=11; iKO 8mT n=7). **G**, Surface ECG at 8mT (under anaesthesia, recording time 5-10mins) highlighted the occurrence of ventricular arrhythmias (PVCs and VT) in iKO (n=7). **H**, Masson’s Trichrome staining at 1mT, 2mT, 4mT and 8mT did not show any detectable increase in fibrosis iKO versus Ctrl hearts. Scale bar=1mm. **I**, qPCR analysis in whole ventricle showing absence of alterations in *Col1a1* and *Col3a1* expression at 4mT and a non-significant upregulation trend at 8mT (n_hearts_=3 per group). **J**, RNA-seq in CMs isolated from iKOs and littermate Ctrls at 2mT identified 292 UP-regulated and 138 DOWN-regulated genes. IPA enrichment gene ontology analysis highlighted changes in CM structural organisation, maturation status as well as mitotic cell cycle. Pie charts on the right represent the percentage of UP-regulated (red) and DOWN-regulated (blue) genes involved in each pathway. **K**, Clustergram of upregulated genes based on Reactome pathway analysis showing gene enrichment by pathways. Red square represents correlation between pathway and gene. **L**, Correlation analysis from 2mT DEG (log2FC (*Dot1L* iKO-Ctrl)) with a neonatal (P1) and adult (P56) CM dataset publicly available (GSE95755) revealed an anticorrelation (R^2^=0.2316) between *Dot1L* iKO DEGs and the maturation process (log2FC (P56-P1)). Percentage of negatively correlated UP- and DOWN-regulated genes are reported in the graph. **M**, mRNA expression heatmap of sarcomeric genes arranged according to log_2_FC in iKO vs Ctrl 2mT CMs. Mature (orange) and immature (green) myofibrillar isoforms are highlighted and T-tubule-related genes are pointed by an arrow. Top statistically significant genes (FDR<0.05) are marked by asterisks. **N**, mRNA expression (RPKM) analysis in 2mT CMs showed DOWN-regulation of transcription factor *Mef2a* and *Srf* in iKOs compared to Ctrls. **O**, Analysis of CMs isolated at 2mT highlighted no changes in length and width between iKOs and littermate Ctrls, indicating no development of cellular hypertrophy (n_cells_=302-678 from from n_hearts_=3 per condition). **P**, Representative confocal images of α-Sarcomeric Actinin staining to highlight Z-line in isolated 2mT CM from Ctrls and iKOs (left). Scale bar: 5µm. Quantification of Z-line spacing revealed altered sarcomere structure in iKO CMs (n_cells_=78 and 86 from n_hearts_=3 in Ctrl and iKO, respectively). **Q**, Representative confocal images of Caveolin3 staining and skeletonized image to highlight t-tubule distribution in isolated 2mT CMs (left). Scale bar: 5µm. Quantification of t-tubule orientation showed higher presence of longitudinal T-tubules and lower level of transverse T-tubules in iKO cells relative to Ctrls (n_cells_=26 and 52 from n_hearts_=3 in Ctrl and iKO, respectively). **R**, Representative images of 2mT isolated mononucleated and binucleated CMs from Ctrls and iKOs. DAPI staining in blue marks nuclei, endogenous tdTomato red signal marks CMs and EdU staining in white labels proliferating CMs. Mice received a daily injection of EdU (300µg/injection) for 4 days prior to euthanasia to identify CMs actively in S phase. Scale bar: 10µm. **S**, Quantification of proliferative EdU^+^ 2mT CMs highlighted a significant increase in iKOs relative to Ctrls. Analysis was performed on absolute number of CMs (left), mononuclear CMs (middle) and binucleated CMs (right) (n_hearts_=3 per group, n_cells_=600 average). **T**, Quantification of relative percentage of mono- and bi-nucleated CMs showed no difference in nucleation status between Ctrls and iKOs (n_hearts_=3 per group, n_cells_=600 average). **U**, Ploidy analysis based on DAPI intensity signal showed no significant differences between Ctrl and KO CMs at 2mT. Specific analysis in EdU^+^ CMs indicated that the majority of events are observed in the categories 1×2n and 2×2n, indicating that the EdU signal is not associated with polyploidization, which indicates productive proliferation (n_hearts_=3 per group, n_cells_=290 average). **V**, Schematic timeline of the myocardial infarction (MI) experiment. Ctrl and iKO mice, induced with Tmx at 8 weeks of age, underwent permanent ligation of the LAD at 1mT. Longitudinal echocardiographic analysis was performed at baseline, 3 days-, 7 days, 14days-, and 28days-post MI and hearts were harvested 7- and 28-days post MI. **W**, Ejection fraction (EF) analysis revealed an improved functional outcome in iKOs compared to littermate Ctrls (#= Significant difference between Ctrl MI and iKO MI. Ctrl Sham n=8; Ctrl MI n=10; iKO Sham n=8, iKO MI n=6). **X**, Representative whole heart images, relative tdTomato fluorescent signal and Masson’s trichrome staining of two-chamber heart sections in Ctrl and iKO mice 7-days and 28-days post MI. Hearts were sectioned every 550µm from apex to suture. Masson’s trichrome staining was performed to label the infarct zone. Scale bar: 2mm. **Y**, Quantification of scar size (Masson’s trichrome) showed a significant reduction in scar size in iKOs compared to Ctrls, both at 7- and 28-days post MI. Infarct size was calculated, for each section, as total infarct cord size divided by total LV circumference (day 7: Ctrl MI n=5; iKO MI n=6; day 28: Ctrl MI n=6; iKO MI n=7). All data were processed with GraphPad Prism. Distribution of the data was tested by Shapiro-Wilk test before performing appropriate statistical analysis. Data are represented as mean±SEM in histograms. Logrank (Mantel-Cox) test and Fisher’s Exact Test were adopted for **D** and **G**, respectively. Two-tailed unpaired t-test was used for **B, E, I, N, S, T, X**. In **F**, data are represented as min to max plot. Row Stat was adopted as statistical analysis. Correlation plot in **J** panel was analysed using Pearson’s analysis. Nested T-test analysis was used in **O**, while Two-way ANOVA test with Bonferroni correction was applied in **W**. Abbreviations: B=Baseline, before Tmx induction. FS=Fractional shortening. LVDd=left ventricular end-diastolic diameter. LVIDd= left ventricular inner diameter in diastole. IVSd= intra ventricular septum in diastole. ECG= electrocardiogram. qPCR= Quantitative real-time polymerase chain reaction. RPKM= Raw Reads Per Kilobase of transcript per Million mapped reads. Edu= 5-ethynyl-2’-deoxyuridine. LAD= Left Anterior Descending.

At two months post-ablation (2mT), no functional abnormalities were observed, with increased wall thickness in iKO hearts as the only significant difference detected by echocardiography and histology (Fig 1E, F, H). From 4mT onwards, iKOs showed significantly reduced cardiac function and survival (Fig.1D), with conduction abnormalities and arrhythmias at 8mT (Fig. G). These findings indicate that continuous DOT1L activity is required to preserve the adult cardiac phenotype beyond its role in developmental maturation. Notably, these abnormalities developed without detectable interstitial fibrosis, with only a trend at 8mT (Fig. 1H, I), suggesting that intrinsic CM alterations rather than secondary fibrotic remodeling underlie the phenotype.

### Loss of DOT1L induces coordinated remodeling of the mature cardiomyocyte phenotype

To determine the transcriptional basis of the phenotype, RNA-seq was performed on isolated CMs two months after *Dot1l* deletion, before overt cardiac dysfunction. Differential expression analysis revealed downregulation of pathways involved in cytoskeletal organization and striated muscle contraction and upregulation of cell-cycle genes, suggesting a reversal of the mature cardiomyocyte program (Fig. 1J, K). Comparison of genes modulated in Dot1l iKOs with those modulated during physiological CM maturation revealed an inverse relationship between gene modulation trends (Fig. 1L). Accordingly, mature sarcomeric isoforms were downregulated in iKO CMs, whereas fetal isoforms were re-expressed together with reduced expression of CM differentiation regulators, including *Mef2a* and *Srf* (Fig. 1M, N).

Structural analyses supported these findings. *Dot1l*-deficient CMs exhibited altered sarcomeric length (Fig. 1P), disrupted t-tubule architecture (Fig. 1Q) and dysregulation of costamere-intercalated disc genes, consistent with remodeling toward a less mature phenotype. Importantly, CM size remained unchanged (Fig. 1O), arguing against classical hypertrophic remodeling and supporting partial dedifferentiation.

Consistent with cell-cycle gene upregulation (Fig.1M), *Dot1l* iKO CMs showed increased EdU incorporation (Fig. 1R, S), particularly in mononuclear cells, without changes in CM nucleation (Fig. 1T) or ploidy (Fig. 1U). Notably, EdU+ cells were predominantly 1×2n and 2×2n, suggesting productive proliferation.

### Partial dedifferentiation is associated with improved recovery following myocardial infarction

Because transient CM dedifferentiation has been linked to reparative responses after injury, we examined the consequences of *Dot1l* deletion following MI (Fig. 1V).

MI was induced after molecular and structural features of CM dedifferentiation had emerged, but before significant baseline dysfunction, allowing assessment of injury responses in an altered CM state. Despite progressive deterioration under long-term physiological conditions, *Dot1l*-deficient hearts showed improved functional recovery following permanent coronary ligation (Fig. 1W), accompanied by reduced infarct expansion and smaller scar size compared with littermate controls (Fig. 1X, Y). The functional benefit was most evident and statistically significant during early remodeling and became less pronounced at later time points.

Collectively, these observations suggest that, although sustained DOT1L deficiency compromises long-term myocardial homeostasis, its initial loss and associated partial CM dedifferentiation are accompanied by improved structural and functional outcomes following MI.

### DISCUSSION

Our study identifies a previously unrecognized role for DOT1L in preserving the mature adult CM phenotype after development. Using inducible cardiomyocyte-specific deletion, we demonstrate that continuous DOT1L activity is required to maintain cardiac structural and functional integrity.

Loss of DOT1L did not simply activate CM proliferation but induced coordinated remodeling of mature CM identity. Downregulation of maturation-associated genes, re-expression of immature sarcomeric isoforms, structural disorganization and activation of cell-cycle programs support a state of partial CM dedifferentiation following DOT1L loss.

Our data suggest that partial relaxation of the mature CM phenotype may generate a permissive state that prevents ischemic damage and/or facilitates reparative responses after injury. Conversely, the progressive deterioration under physiological conditions indicates that prolonged disruption of this program compromises myocardial homeostasis.

Together, these findings establish DOT1L as a regulator of adult CM phenotype maintenance and suggest that transient modulation of DOT1L activity may provide an opportunity to improve myocardial repair while preserving mature CM identity required for long-term cardiac homeostasis.

## Author contributions

C. Facchi performed and analysed MI and echocardiographic experiments, CM maturation characterization and drafted the manuscript. Z. Yu performed the experiments on cardiomyocyte proliferation. N. Fanotti performed MI surgery and support with the animal experiments. G. Paracini analyzed histological data. MGB. Hayes, M. Chiesa and F. Bergeretti performed bioinformatic analysis. Y. Gu and E. Pizzo analyzed ECG data. C. D’Onofrio analyzed data. ND. Dalton performed echocardiographic analysis. KL Peterson, Ju Chen, S Heinz N. Guimarães-Camboa and SM. Evans supervise and gave critical input on the project. P Cattaneo performed experiments, oversaw the entire study, drafted and edited the manuscript. All authors reviewed and approved the final article.

## Footnote

Nonstandard Abbreviations and Acronyms

CM cardiomyocytes

MI myocardial infarction

LAD Left Anterior Descending

RPKM Raw Reads Per Kilobase of transcript per Million mapped reads

Edu 5-ethynyl-2’-deoxyuridine.

## Data Availability

All sequencing data have been deposited in GEO under accession number GSE350158 All data are available from the corresponding authors upon reasonable request.

